# Conserved patterns of lifespan, healthspan, and premature ageing in eusocial Hymenoptera

**DOI:** 10.64898/2026.11.29.770020

**Authors:** Natasha A. Vacca, Karl M. Glastad, Floria M.K. Uy

**Affiliations:** Department of Biology, University of Rochester, Rochester, NY, USA

**Keywords:** ageing, ant, *Harpegnathos saltator*, lifespan, longevity, parasite, transcriptome, wasp, *Polistes fuscatus*, *Xenos peckii*

## Abstract

Social insects represent powerful systems to decode ageing and longevity, as striking differences in lifespan are mediated by plasticity instead of fixed genetic differences. Here, we identified gene expression associated with short-lived workers and long-lived reproductives in the ant *Harpegnathos saltator* and the wasp *Polistes fuscatus*. These species represent two independent origins of eusociality yet share ideal similarities in reproductive plasticity and lifespan differences between castes. We discovered that long-lived queens showed consistent signatures of hormonal and chromatin maintenance. Instead, short-lived workers showed conserved upregulation of genes from the mitochondrial electron transport chain, suggesting a tradeoff between energy production and intracellular damage. To compare signatures of ‘good’ and ‘bad’ longevity, we leveraged parasite-induced reprogramming of short-lived wasp workers into a novel long-lived but non-reproductive phenotype. We found that signatures linked with ‘good longevity’ showed functional enrichment for genes involved in signal transduction, cell-cell communication, and transcriptional regulation. Additionally, genes implicated in chromatin regulation suggest a role of increased fidelity or maintenance of the epigenome to ensure healthy ageing. In infected workers with ‘bad longevity’ and a presumed decreased healthspan, we detected strong enrichment of terms associated with development and elevated expression of multiple developmental genes, consistent with the antagonistic pleiotropy theory of ageing. Finally, our results in the ants and wasps show remarkable consistencies in age-matched flies with ‘good’ and ‘bad’ longevity. Our work provides novel evidence for conserved patterns of lifespan polyphenisms in eusocial Hymenoptera, highlighting the potential of non-model systems to decode the determinants of ageing.

## INTRODUCTION

Essentially all multicellular metazoans undergo the process of ageing, resulting in physiological changes typically characterized by a decline in function as an organism approaches end of life (López-Otín et al., 2013). At the cellular level, ageing is associated with an accumulation of damage and dysfunction in multiple dimensions, much of which is conserved across animals (López-Otín et al., 2023). Indeed, age-associated signatures of damage are so consistent they have been collectively termed the “hallmarks of ageing”, and include an accumulation of DNA damage, decline in the health of the proteome (proteostasis), increased cellular senescence, changes in the epigenome, and accumulation of mitochondrial dysfunction (López-Otín et al., 2023, López-Otín et al., 2013) This multidimensional accumulation of dysfunction is thought to underly the decline in physiological integrity associated with ageing, leading to the decline in health as an organism approaches end of life (end of healthspan), as well as ultimately precipitating end of life in many cases (end of lifespan) (Crimmins, 2015). Despite the consistency of the ageing process at the cellular level our understanding of the ultimate causes of ageing are still limited. These gaps stymie our understanding of longevity as well as development of strategies to extend healthspan, thus representing a major healthcare burden as populations age (Culig et al., 2023).

Social insects represent powerful systems within which to study the evolution and mechanisms underlying ageing and lifespan (Kramer et al., 2016, Jemielity et al., 2005). In social insects, non-reproductive (‘worker’) and reproductive (‘queen’) individuals are produced from the same effective genome via plasticity yet display remarkably distinct phenotypes (Heinze & Schrempf, 2008, Wilson, 1979). Across essentially all social insects, reproductive state and lifespan are consistently coupled, with reproductive individuals showing consistently longer lifespans than non-reproductives (Kramer et al., 2016) Therefore, in social insects closely related individuals feature a dramatic difference in lifespan, often 4-40-fold (Rueppell, 2009). Importantly, these differences in lifespan are entirely due to mechanisms of plasticity such as epigenetic change and not fixed genetic differences (Vaiserman, 2014). Thus, social insects represent an outstanding system within which to study how gene regulation can accomplish unparalleled differences in lifespan without changes to the underlying genetic code (Kozeretska et al., 2017, Orr & Goodisman, 2023). Because of this, comparisons between castes that vary in their lifespans can facilitate detection of conserved as well as novel candidate genes and pathways crucial to modulation of ageing and lifespan (Jemielity et al., 2005).

Here, we utilized a comparative approach to identify genes associated with short- and long-lived castes in two species representing independent origins of eusociality: the ant *Harpegnathos saltator* and wasp *Polistes fuscatus*. Importantly, both systems are highly similar in their maintenance of adult caste, making them ideally comparable. Unlike most ants, *Harpegnathos saltator* workers can retain reproductive plasticity and ascend to a queen-like phenotype termed gamergate (Peeters & Hölldobler, 1995, Peeters & Crewe, 1984). In the wasp *Polistes fuscatus*, one foundress ascends to dominance while other foundresses retain the queen-like phenotype, with both subordinate foundresses and workers retaining reproductive plasticity (Reeve, 1991, Uy et al., 2021). Further, in *P. fuscatus*, we also took advantage of an alternative phenotype induced by a parasitic insect, *Xenos peckii* (Strepsiptera). Similarly to a parallel system in Europe, this parasite presumably reprograms short-lived workers to live as long as queens while hindering reproduction, which eliminates the trade-off between fecundity and longevity in queens (Beani et al., 2021, Beani, 2006). Therefore, this novel parasite-induced phenotype provides the ideal testing ground to explore the tradeoff between lifespan and healthspan while controlling for caste. Intriguingly, our recent work highlighted signatures of signatures of oxidative stress in infected workers during development, compared to uninfected queen and worker brood (Vacca et al., 2026). Despite the striking extension of lifespan, adult in workers of *P. dominula* infected by *X. vesparum* experienced mild neuroanatomical changes (Gandia et al., 2022), but strong cognitive challenges (Carvalho da Silva et al., 2025, Jernigan & Uy, 2023) and differential gene expression (Geffre et al., 2017) in the European system.

Leveraging both systems, we identified genes whose expression characterizes short- and long-lived castes consistently in both species. We predicted that short-lived workers that perform all tasks for the colony experience strong energetic and metabolic needs compared to long-lived queens, at the cost of worker lifespan. We further utilized the infected long-lived workers to identify genes that characterized long-lived individuals with signatures of functional decline from those that do not. We predicted that infected workers would show gene expression associated with physiological, metabolic dysfunction, and/or neurodegeneration. Finally, we used data from *Drosophila melanogaster* to compare age-matched flies (Zane et al., 2023), showing physiological decline to those that do not, to confirm differential expression in key longevity genes and/or biological functions or pathways detected in the ants and wasps.

## METHODS

### Data collection for both species

For wasp survival curves, we used the established protocol used to rear colonies in laboratory conditions, founded by newly established queens with their subordinate foundresses. Cages containing individual colonies were placed in a controlled temperature and humidity chamber that reflected yearly seasonality in western New York (Vacca et al., 2026). We also followed the experiment that tested for lifespan differences between infected and uninfected wasps in the parallel European system (Beani et al., 2021) to confirm the same patterns in our focal system. Specifically, we compared the lifespan of uninfected gynes (pfGY), workers infected with one female *X. peckii* (pfIW), and uninfected workers (pfUW) using Kaplan-Meier log-rank tests with subsequent pairwise comparisons, including a Holm adjustment. To record lifespan and survival, we gave each individual wasp a unique color marking and a code according to colony of origin as soon as it emerged as an adult (pfGY = 72, pfIW = 23, pfUW = 36, N = 36 colonies). For the ant survivorship curves, we utilized a *H. saltator* dataset from 2023 that demonstrated lifespan differences between Gamergates (hsGG) and workers (hsW) (Glastad et al., 2023). In this published study, a total of 48 colonies were founded with 30 age-matched workers and painted with individual codes. Nests were reared in plastic boxes that included a plaster nest chamber that was kept wet to prevent the desiccation of ant brood. Colonies were maintained under stable and naturalistic conditions of 25°C, controlled humidity, a 12-hour light/dark cycle and fed live crickets three times a week. To confirm castes, hsGG were identified by scoring dueling and the other ants were confirmed as hsW.

For gene expression analyses, we collected wild type *P. fuscatus* (pfGY = 4, pfUW = 6, pfIW = 5) at the Robert H. Treman State Park, Ithaca, NY, USA. This natural population shows consistent infection (Schrader, 1924) and is the source of our laboratory stock. We then transported the wasps to the laboratory in deli cups with pre-punched holes that maintain air flow. The *H. saltator* dataset belongs to the previous study (Glastad et al., 2023). For both species, RNA was extracted from these freshly dissected individual brains. The wasp tissue consisted of brain and neuroendocrine glands. Further, the wasp transcriptomic data was obtained by sequencing following a previous study of infected and uninfected brood (Vacca et al., 2026). The data were deposited in NCBI under SRA: PRJNA1554434. The equivalent ant transcriptomes were obtained by sequencing as described by a previous study (Glastad et al., 2023) and taken from this published dataset (SRA: PRJNA876839). This data was analyzed with the following modification: all hsGG samples older that 250 days were excluded to make the dataset more comparable to the *P. fuscatus* data, followed by reanalysis as in the previous ant study (Glastad et al., 2023).

Further, we took advantage of a fly database that implemented a smurf assay, available in NCBI GEO under GSE219063 (Zane et al., 2023). This assay serves as a robust marker of biological age in *Drosophila melanogaster*, using a non-invasive assessment of increased intestinal permeability measured by the ingestion of food labeled with non-toxic blue dye FD&C (Rera et al., 2012). Specifically, the smurf assay is a two phase-age mathematical model that describes longevity curves using ageing-dependent linear increase of the smurf proportion (Tricoire & Rera, 2015), providing the ideal comparison to our social insect data. The proportion of smurfs (bad longevity) increased as a function of time, providing data for 40-day-old flies, serving as a reliable age-matched comparison of ‘good’ or ‘bad’ longevity to the social insect datasets.

### Gene expression analyses

To identify which genes showed conserved patterns of differential expression in both social insect species, we performed DGE analysis comparing reproductive and non-reproductive samples. We limited our analyses to genes showing homology between species, using reciprocal best hit BLAST (Moreno-Hagelsieb & Latimer, 2008) to establish homologs. Using DESeq2 v. 1.50.2 we implemented pairwise comparisons to determine genes biased between natural caste, lifespan phenotypes, and to further distinguish types of longevity. The equivalent castes between species included short-lived hsW and pfUW, along with long-lived wasp hsGG and pfGY. We used pheatmap v. 1.0.13 (Kolde, 2025) to create clustered heatmaps that compared gene expression between short-lived and long-lived castes.

To analyze general longevity signatures, we leveraged all long-lived categories: hsGG, pfGY and pfIW. We then categorized the two long-lived castes of hsGG and pfGY as those with good longevity, and pfIW as those with bad longevity. For the ant and wasp datasets to be consistent for analyses, genes were considered differentially expressed (DEGs) if the p-adj value was < 0.05 with a Benjamini–Hochberg correction. We implemented VennDetail v1.20.0 (Guo K & B., 2024) and the ‘ggvenn’ R package to analyze and visualize the overlap of DEG between experimental categories, respectively. Further, we utilized gprofiler2 v0.2.3 to perform functional enrichment analyses (ORA) using GO terms. Finally, we used DAVID (Sherman et al., 2022, Huang et al., 2009) to identify enriched functional categories associated with the *Drosophila melanogaster* homologs of our DEGs. For consistency, all DEG analyses were performed as described for the ant and wasp comparisons above, using *D. melanogaster* homologs as a background set of genes. Specifically, we used GO BP FAT to target a filtered subset of GO Biological Process (BP) across all three species, visualizing the top 10 GO terms. All DEG and gene ontology enrichment results are found in the supplementary material (Suppl. Table 1, 2).

## RESULTS & DISCUSION

Utilizing rigorous characterization of caste lifespan using multiple nests under identical conditions, we first confirmed the lifespans of *P. fuscatus* worker (pfUW), gynes (pfGY), and infected workers (pfIW; Fig 1 A), matching data for *H. saltator* (**Fig 1B**). In both species, we observed a precipitous decline in worker survival, matching previous studies in *H. saltator* (Glastad et al., 2023, Liebig & Poethke, 2004), and confirming the lifespan disparity between reproductive and non-reproductive baseline wasp castes (χ² = 201, df = 2, p < 0.001, pfGY versus pfIW, p < 0.001). Further, we confirmed the extended lifespan of pfIW (Fig 1A, orange; infected workers versus uninfected workers p < 0.001; infected workers versus gynes p > 0.05). Our results in the focal North American system mirror the longevity and survival of *P. dominula* workers infected by *X. vesparum* in Europe (Beani et al., 2021), providing evidence for consistent effects by these specialized parasites in parallel systems.

**Figure 1.**
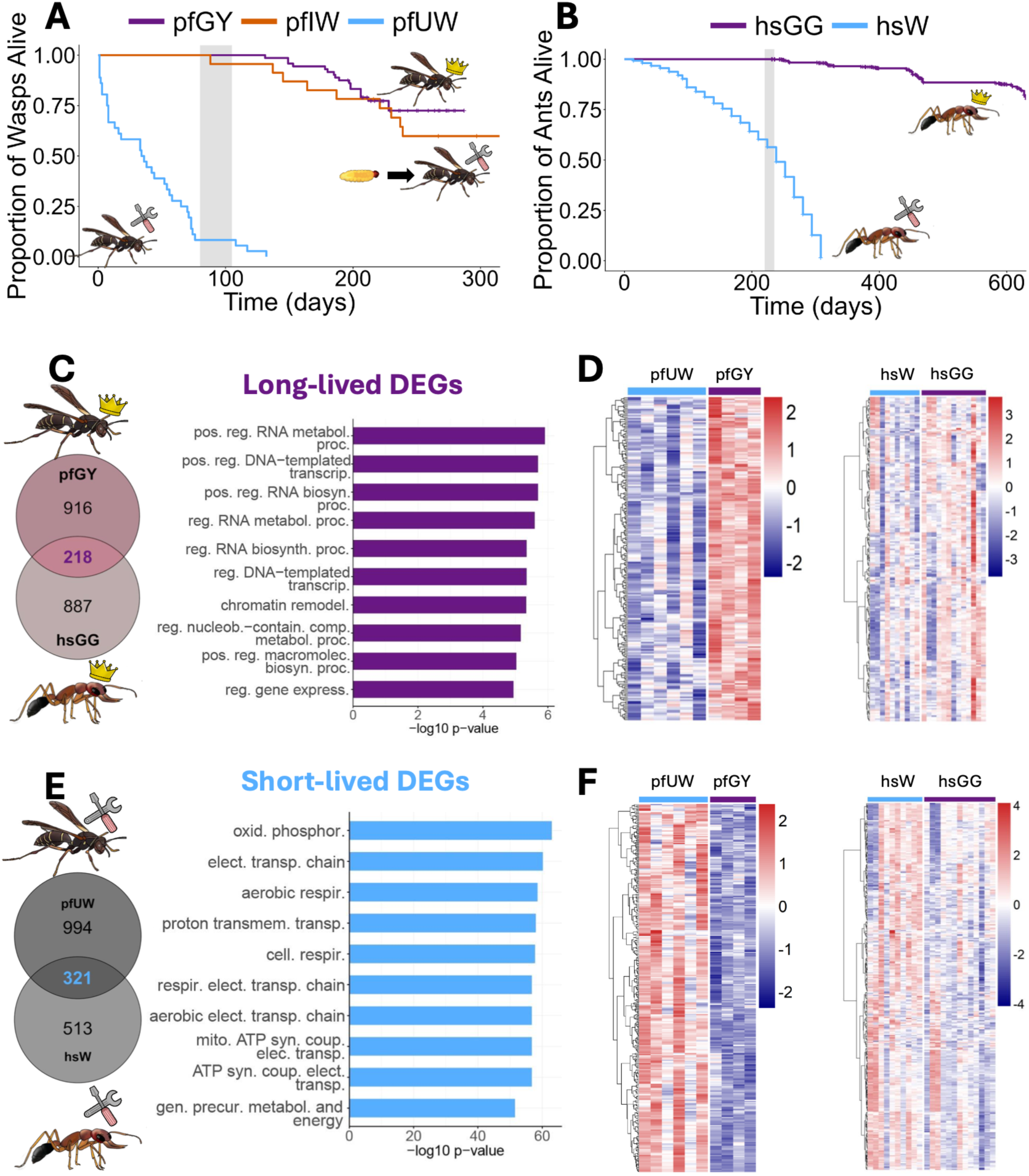
Consistent lifespan and gene expression bias shared between ants and wasps. **A-B**: lifespan curves for sample types for *P. fuscatus* (A) and *H. saltator* (B), with data for panel B taken from the published study (Glastad et al., 2023) Grey indicates rough ages for which samples were collected for workers in each species. **C**: Venn diagrams illustrating the number of shared differentially expressed genes between long-lived hsGG and pfGY(left), as well as the top 10 gene ontology terms for Biological Processes (BP) enriched among *D. melanogaster* homologs for these genes (right). **D**: heatmaps of the genes in C showing expression in workers and reproductives of each species (n=218). **E:** Venn diagrams illustrating the number of shared DEGs (left) between *H. saltator* hsGG and pfGY, as well as the top 10 gene ontology terms (BP) enriched among *D. melanogaster* homologs for these genes. **F**: heatmaps of the genes in E showing expression in workers and reproductives of each species (n=321). For all GO terms, see Supplementary Table 2.

When comparing differentially expressed genes (DEGs) between species, we identified 218 genes showing significant bias to both long-lived hsGG and pfGY (Fig 1C; Fishers exact test overlap: p = 3.5e-12), generally showing functional enrichment for developmental functions, transcriptional regulation, intercellular signaling, and differentiation (Supp. Table 1). We observed multiple genes implicated in hormonal regulation shared in their differential expression in both species, including *InR*, *br,* and *Met/gce* (Suppl. Table 1). Furthermore, multiple terms related to chromatin regulation were enriched among reproductives, and we observed a suite of chromatin regulators more highly expressed in reproductives of both species, including *Iswi*, *trr*, *Sin3A*, *ash1*, *ash2* and members of the polycomb repressive complex (Suppl. Table 1).

We also identified 321 homologous genes showing consistent expression bias to workers of both species (Fig 1E; Fishers exact test overlap: p = 1.5e-70). In contrast to long-lived reproductives, we observed a stark enrichment of genes related to metabolism, in particular engagement of the electron transport chain in mitochondria. Indeed, we observed 22 NADH dehydrogenase subunits and 20 mitochondrial ribosomal proteins, strongly indicating elevated activity of mitochondria in the brains of workers of both species. Mitochondrial ribosomal protein expression has been negatively associated with lifespan (Houtkooper et al., 2013), and more generally the mitochondrial electron transport chain is thought to be a major source of age-related cellular damage (Dai et al., 2014). Thus, while we observed a consistent signal of reproductives showing signatures of hormonal signaling and chromatin maintenance, workers showed a conserved signature of elevated aerobic respiration via mitochondrial ETC, potentially associated with their short lifespan and prioritization of energy production at the cost of increased intracellular damage (Lucas & Keller, 2014).

Including the infected *P. fuscatus* workers that show extended worker lifespan (but no reproduction) next allowed us to contrast 84 genes associated with worker identity (regardless of lifespan) and 237 genes associated with being a short-lived worker (Fig 2A, B). Genes linked with short-lived worker status (biased to hsW and pfUW) not biased to infected workers, as well as genes shared by short-lived and infected workers showed remarkable consistencies. Specifically, largely similar enrichment and contributing genes as those associated with general worker status (Fig 1E, F), strikingly enriched for mitochondrial and oxidative phosphorylation related terms (Suppl. Table 2). Overall, it appeared that worker status in general is associated with heightened activity of mitochondria and aerobic respiration, but only a subset of genes was elevated in the longer-lived infected workers. Nevertheless, over 30% (22/71 genes with a *D. melanogaster* homolog) of genes shared among workers were directly involved in mitochondrial function in *D. melanogaster*. This suggests that mitochondrial aerobic respiration is associated with worker status in general, regardless of lifespan, but that short-lived workers show considerably more upregulation of mitochondria-related genes. This pattern may indicate that the extended lifespan of infected workers is associated with a partial attenuation of the worker ‘life fast, die young’ phenotype, and this is associated with only partial elevation of aerobic respiration.

**Figure 2.**
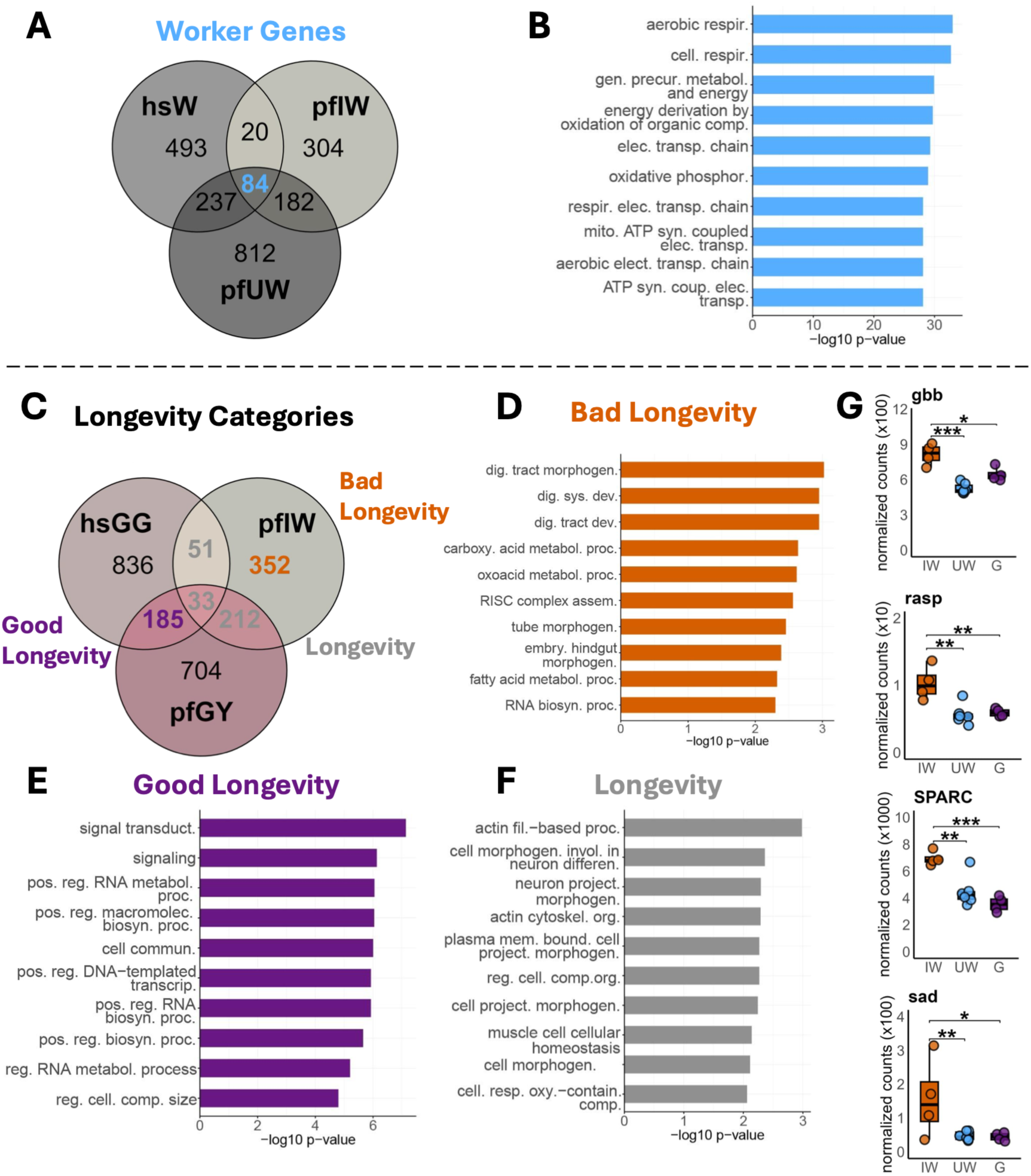
Comparison of conserved signatures of ageing categories in ants and wasps. **A**: Venn diagram illustrating genes consistently biased to all worker types here (hsW, pfW, pfIW) as compared to reproductives of the same species. **B**: Top 10 gene ontology terms enriched among *D. melanogaster* homologs of genes highlighted in blue in panel A. **C**: Venn diagram illustrating DEGs associated with three categories of ageing- and their respective overlaps (matched colors). **D-E**: Top 10 gene ontology terms enriched among *D. melanogaster* homologs of DEGs corresponding to the longevity categories of genes highlighted in panel C. **G**: Four example development-associated genes for the three wasp categories: showing pronounced elevation in long-lived infected workers (pfIW) relative to both short-lived pfW as well as long-lived pfGY. For other GO terms, see Supplementary Table 2.

We next leveraged infected workers and our comparison of reproductive castes to distinguish genes associated with general longevity in our species (biased to at least two of hsGG, pfGY, or pfIW), those associated with ‘bad longevity’ (biased to pfIW only), and those associated with ‘good longevity’ (those biased to hsGG and pfGY) (Fig 2C-F). We observed that genes associated with ‘good’ longevity showed functional enrichment for genes involved in signal transduction and cell-cell communication (e.g. *InR*, *RhoGAP* genes, glutamate and 5-HT receptors) and transcriptional regulation (e.g. *Isiw*, *Sirt7*, *Su(z)12*, *trr*; Fig 2E). Most genes implicated in chromatin regulation associated with reproductive caste were enriched among this list, suggesting that increased fidelity or maintenance of the epigenome may be important to ensuring healthy ageing in reproductive eusocial Hymenoptera (Vaiserman, 2014, Vaiserman et al., 2018). Further, we observed several components of the nuclear pore complex (*Nup205*, *Nup107*, *Nup358*), as well as a protein that serves as an interface between the nuclear pore and active chromatin (*AHCTF1*) being upregulated in good longevity castes. Together, the patterns suggest how enhanced regulation of the nuclear pore may also contribute to healthy ageing in these systems as has been seen in other models (D’Angelo et al., 2009, Sakuma et al., 2022, Zhou et al., 2025). Genes associated with general longevity (Fig 2C) were enriched for functions related to actin and cytoskeletal organization and maintenance of cellular homeostasis. This may be due to increased demand on maintenance of cellular fidelity over a generally extended lifespan seen in these individuals. Further, increased expression of actin and cytoskeletal genes may represent increased fidelity of the actin cytoskeleton, which is known to decline in organization with age in model systems (Averbukh et al., 2026).

We next examined genes that showed bias to long-lived infected workers not showing bias to reproductives of either caste (as compared to the respective short-lived workers). We found a strong enrichment of terms related to development and developmental transcription factors, as well as several biosynthetic processes (Fig 2D). The striking enrichment of developmental terms in an adult organism that shows putative decreased healthspan is of particular interest, as this is consistent with the antagonistic pleiotropy theory of ageing (Williams, 2001, Blagosklonny, 2010). Indeed, several genes known to act during developmental patterning showed considerable elevation in infected workers relative to both short-lived workers and long-lived gynes (Fig 2G).

To further gain insight and contextualize our findings, we compared our data to a *Drosophila melanogaster* dataset examining premature ageing, utilizing the so-called “Smurf” assay (Rera et al., 2012). We identified DEGs between day 40 flies showing positive or negative gut permeability (“Smurf” or “non-smurf” respectively) (Zane et al., 2023) and compared these to our lists of longevity types from Figure 2. We found 12 genes characterizing short-lived castes also showing higher expression in Smurf flies (Fig 3A & B), the majority of which were associated with mitochondrial functions (*Vha26*, *MPV17L*, *COX7B*, *ND-15*), lysosome function (*lama*, *Gba1a*, *RNASEK*), as well as the translation initiation factor *eIF1*, overall suggesting an elevated metabolic and oxidative state in short-lived individuals, and that these genes are consistent in prematurely ageing flies. We observed that genes associated with ‘bad longevity’ that also showed expression bias to Smurf flies were associated with transmembrane import, proteostatic stress response, and iron homeostasis (Fig 3C & D). Both *Fer2LCH* and *Fer1HCH* showed bias to ‘bad longevity’ and Smurf flies, suggesting a role for management of iron, and potential ferroptosis in a decline in healthspan in insects (Fu et al., 2025).

**Figure 3.**
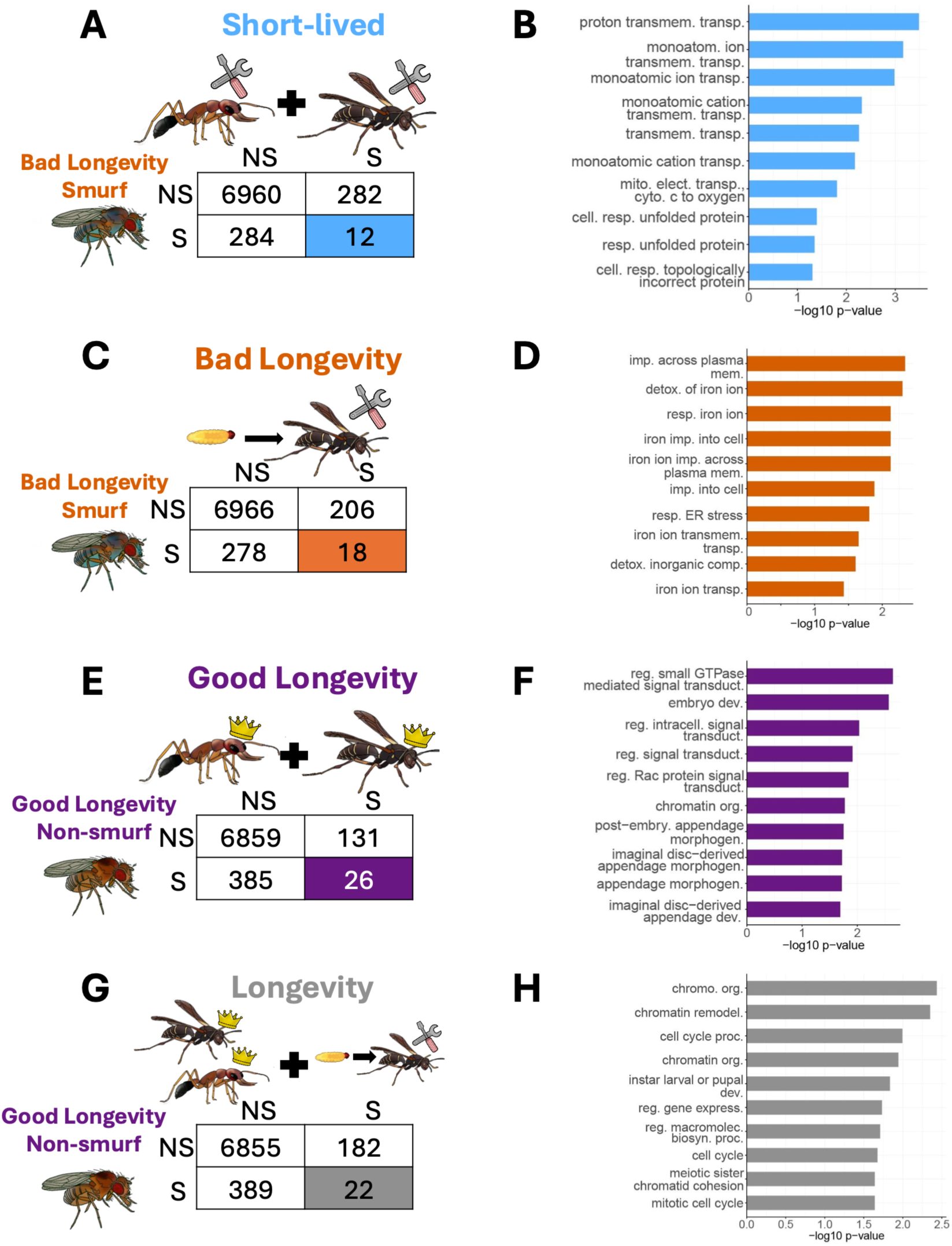
Genes associated with lifespan and longevity types showing conserved ageing-associated patterns in *D. melanogaster*. **A**: Genes showing bias to short-lived workers to the two hymenopteran species and for smurf flies (bad ageing). NS: genes not significantly differing in expression, S: genes significantly differing in expression in each comparison **B:** Top 10 gene ontology terms enriched among *D. melanogaster* homologs (highlighted in blue, panel A). **C:** Genes showing bias to both bad ageing and bad longevity in pfIW and smurf flies, respectively. NS: genes not significantly differing in expression, S: genes significantly differing in expression in each comparison. **D**: Ontology terms enriched for fly homologs highlighted in orange (panel C). **E:** Genes showing bias for both good ageing and good longevity for non-smurf flies and long-lived reproductives. NS: genes not significantly differing in expression, S: genes significantly differing in expression in each comparison. **F**: Ontology terms enriched among fly (highlighted in purple, panel F). **G**: Genes showing bias for good ageing in non-smurf flies and general longevity in all long-lived categories. NS: genes not significantly differing in expression, S: genes significantly differing in expression in each comparison. **H:** Ontology terms enriched among fly (highlighted in grey, panel H). For all enrichment analyses, we depict the TOP 10 GO terms for Biological Processes only.

Finally, we observed 26 genes categorized as ‘good longevity’ associated also showing bias in expression to non-Smurf flies (Fig 3E). These genes showed enrichment for GTPase signal transduction, and included *RhoGEF* (*cyst*), a Ras GDP (*Sos*) and *RhoGAP92B*. Further, 30% of these genes (8/26) had functions directly related to the maintenance of chromatin (Fig 3F), including multiple repressors (*Psc*, *Su(z)12*, *HIPP1*, *Asx*; Suppl. Table 1). These genes are consistent with mitigation of two of the so-called “hallmarks of ageing”: Deregulated nutrient sensing (GTPase signal transduction) and epigenetic alterations (D’Angelo et al., 2009). That is, a decline in GTPase signal transduction in short-lived or ‘bad longevity’ individuals may be associated with deregulated nutrient sensing and transduction, possibly leading to elevated mitochondrial activity or regulatory decline (as see in short lived individuals; Fig 1E, 3B). The consistent enrichment of genes associated with chromatin maintenance and gene regulation among long-lived individuals, as well as healthy ageing flies may be associated with elevated maintenance of the epigenome to ‘keep it in place’ relative to short-lived or ‘bad longevity’ individuals. Indeed, one consistent signal of cellular ageing across model systems is a dysregulation of heterochromatin (Maures et al., 2011, Ni et al., 2012, Bracken et al., 2007), often facultative heterochromatin, mediated by polycomb group proteins. Our finding of multiple members of the polycomb repressive complex elevated in ‘good longevity’ individuals may represent a signal of increased fidelity of this repression, which is absent from ‘bad longevity’ and short-lived individuals. In particular, loss of facultative heterochromatin has been associated with de-repression of developmental or cell type specific genes (Yang et al., 2023), as well as a decline in glycolysis in favor of oxidative phosphorylation (Ma et al., 2018), both of which are consistent with signatures seen in our short-lived (Fig 1E) or ‘bad longevity’ (Fig 2D) samples.

## CONCLUSIONS

Here, we identify genes showing a conserved pattern of caste bias in two independent eusocial hymenopterans. By incorporating a unique worker state in wasp which shows lifespan similar to wasp reproductives but without reproductive activation, we were further able to distinguish genes that characterize short- and long-lived castes. Our findings of a strong signature of upregulation of mitochondrial genes in short-lived individuals are consistent with heightened oxidative phosphorylation, a major source of reactive oxygen species which are known to drive age-related cellular damage (Picca & Ferrucci, 2026). This is consistent with a prioritization of energy production at the cost of lifespan. Mitochondria have a strong link to ageing, with maintenance of healthy mitochondria being associated with longer lifespan (Picca & Ferrucci, 2026) and age-related decline associated with mitochondrial dysfunction (Somasundaram et al., 2024). While we cannot distinguish mitochondrial health of workers from our data, it is possible that the upregulation of mitochondrial genes is reflective of homeostatic compensation for decline of endogenous mitochondrial health (Stauch et al., 2014).

We further find that genes biased to long-lived individuals that show ‘healthy longevity’ are associated with intra- and intercellular signaling and regulation of gene expression (Fig 2E). Both fidelity of intercellular signaling and the epigenome are known to decline with normal ageing, suggesting the ‘good longevity’ seen in eusocial reproductives is associated with a concerted increase in genes regulating these processes, to potentially counteract this decline. Workers infected with *X. peckii* that feature a reproductive-like lifespan, but putative cognitive defects (‘bad longevity’) instead show increased expression of multiple developmental genes, consistent with genomic dysregulation with increased age. Taken together, this may suggest that in long-lived ‘good longevity’ reproductives epigenomic fidelity blocks this age-related dysregulation of developmental genes, but this does not occur in long-lived infected workers, potentially contributing to their negative phenotypes.

Finally, by comparing to data from *D. melanogaster* contrasting premature ageing and healthy individuals (Zane et al., 2023), we show that these general patterns are consistent in a solitary fly. Overall, while needing functional validation, this work highlights conserved patterns characterizing lifespan polyphenism in eusocial hymenopterans, and its consistency with what has been seen in more conventional model systems.

## AUTHOR CONTRIBUTIONS

NAV and KMG analyzed the data. NAV provided the illustrations for the figures. FMKU and KMG wrote the first draft of the manuscript. All authors reviewed and approved the final manuscript.

## ACKNOWLEDGEMENTS

We thank James Brophy and the staff of Robert H. Treman park for logistical support to collect uninfected and infected wasps that were reared in laboratory conditions, collected from our long-term studied natural population under permit OPHRP FL01 issued by the New York Office of State Parks. This work was supported by 1R35GM156744 (KMG), The Packard Foundation Fellowship for Science and Engineering (KMG), University of Rochester to NAV (FMKU), and a grant from the US National Institute on Aging P30AG092746 (FMKU and KMG).

## DATA AVAILABILITY STATEMENT

The sequencing datasets generated and analyzed during the current study are available in the following NCBI repositories: the wasp dataset was deposited as SRA: PRJNA1554434, the published ant dataset as SRA: PRJNA876839, and the fly published dataset as NCBI GEO as GSE219063.

## SUPPLEMENTARY DATA

**Supplementary table S1**. Inclusive list of all significant gene ontology terms (Biological Processes only) enriched among comparisons presented here, with comparisons denoted in column A.

**Supplementary Table S2**. All DEGs presented for this study, organized by specific comparisons and which categories they represent. pfIW: infected *P. fuscatus* workers, pfUW: *P. fuscatus* uninfected workers. hsW: *H. saltator* workers. pfGY: *P. fuscatus* Gyne. hsGG: *H. saltator* gamergate.

## REFERENCES

Averbukh, M., Wang, T., Garcia, G. & Higuchi-Sanabria, R. 2026. Alterations of actin in aging. Journal of Cell Science 139: jcs264775.

Beani, L. 2006. Crazy wasps: when parasites manipulate the *Polistes* phenotype. Annales Zoologici Fennici: 564–574.

Beani, L., Dallai, R., Cappa, F., Manfredini, F., Zaccaroni, M., Lorenzi, M. C. & Mercati, D. 2021. A Strepsipteran parasite extends the lifespan of workers in a social wasp. Scientific Reports 11: 1–10.

Blagosklonny, M. V. 2010. Revisiting the antagonistic pleiotropy theory of aging: TOR-driven program and quasi-program. Cell Cycle 9: 3171–3176.

Bracken, A. P., Kleine-Kohlbrecher, D., Dietrich, N., Pasini, D., Gargiulo, G., Beekman, C., Theilgaard-Mönch, K., Minucci, S., Porse, B. T., Marine, J. C., Hansen, K. H. & Helin, K. 2007. The Polycomb group proteins bind throughout the INK4A-ARF locus and are disassociated in senescent cells. Genes Dev 21: 525–30.

Carvalho da Silva, R., Cappa, F., Uy, F. M. & Baracchi, D. 2025. Compromised minds: cognitive decline in a social insect correlates with parasitism status. Journal of Experimental Biology 228: jeb250887.

Crimmins, E. M. 2015. Lifespan and healthspan: past, present, and promise. The Gerontologist 55: 901–911.

Culig, L., Sahbaz, B. D. & Bohr, V. A. 2023. Effects of lifespan-extending interventions on cognitive healthspan. Expert Reviews in Molecular Medicine 25: e2.

D’Angelo, M. A., Raices, M., Panowski, S. H. & Hetzer, M. W. 2009. Age-dependent deterioration of nuclear pore complexes causes a loss of nuclear integrity in postmitotic cells. Cell 136: 284–295.

Dai, D.-F., Chiao, Y. A., Marcinek, D. J., Szeto, H. H. & Rabinovitch, P. S. 2014. Mitochondrial oxidative stress in aging and healthspan. Longevity & healthspan 3: 6.

Fu, H. J., Zhou, X. Y., Qin, D. L., Qiao, Q., Wang, Q. Z., Li, S. Y., Zhu, Y. F., Li, Y. P., Zhou, J. M. & Cai, H. 2025. Inhibition of ferroptosis delays aging and extends healthspan across multiple species. Advanced Science 12: 2416559.

Gandia, K. M., Cappa, F., Baracchi, D., Hauber, M. E., Beani, L. & Uy, F. M. K. 2022. Caste, Sex, and Parasitism Influence Brain Plasticity in a Social Wasp. Frontiers in Ecology and Evolution 10.

Geffre, A. C., Liu, R., Manfredini, F., Beani, L., Kathirithamby, J., Grozinger, C. M. & Toth, A. L. 2017. Transcriptomics of an extended phenotype: parasite manipulation of wasp social behaviour shifts expression of caste-related genes. Proceedings of the Royal Society B: Biological Sciences 284: 20170029.

Glastad, K. M., Roessler, J., Gospocic, J., Bonasio, R. & Berger, S. L. 2023. Long ant life span is maintained by a unique heat shock factor. Genes & Development 37: 398–417.

Guo K & B., M. (2024) VennDetail: A package for visualization and extract details. pp.

Heinze, J. & Schrempf, A. 2008. Aging and reproduction in social insects–a mini-review. Gerontology 54: 160–167.

Houtkooper, R. H., Mouchiroud, L., Ryu, D., Moullan, N., Katsyuba, E., Knott, G., Williams, R. W. & Auwerx, J. 2013. Mitonuclear protein imbalance as a conserved longevity mechanism. Nature 497: 451–457.

Huang, D. W., Sherman, B. T. & Lempicki, R. A. 2009. Systematic and integrative analysis of large gene lists using DAVID bioinformatics resources. Nature Protocols 4: 44–57.

Jemielity, S., Chapuisat, M., Parker, J. D. & Keller, L. 2005. Long live the queen: studying aging in social insects. Age 27: 241–248.

Jernigan, C. M. & Uy, F. M. 2023. Impact of the social environment in insect sensory systems. Current Opinion in Insect Science 59: 101083.

Kolde, R. (2025) Pretty Heatmaps [R Package Pheatmap Version 1.0.13]. pp.

Kozeretska, I. A., Serga, S. V., Koliada, A. K. & Vaiserman, A. M. (2017) Epigenetic regulation of longevity in insects. In: Advances in insect physiology, Vol. 53. pp. 87-114. Elsevier.

Kramer, B. H., van Doorn, G. S., Weissing, F. J. & Pen, I. 2016. Lifespan divergence between social insect castes: challenges and opportunities for evolutionary theories of aging. Current Opinion in Insect Science 16: 76–80.

Liebig, J. & Poethke, H. J. 2004. Queen lifespan and colony longevity in the ant Harpegnathos saltator. Ecological Entomology 29: 203–207.

López-Otín, C., Blasco, M. A., Partridge, L., Serrano, M. & Kroemer, G. 2013. The hallmarks of aging. Cell 153: 1194–1217.

López-Otín, C., Blasco, M. A., Partridge, L., Serrano, M. & Kroemer, G. 2023. Hallmarks of aging: An expanding universe. Cell 186: 243–278.

Lucas, E. R. & Keller, L. 2014. Ageing and somatic maintenance in social insects. Current Opinion in Insect Science 5: 31–36.

Ma, Z., Wang, H., Cai, Y., Wang, H., Niu, K., Wu, X., Ma, H., Yang, Y., Tong, W., Liu, F., Liu, Z., Zhang, Y., Liu, R., Zhu, Z. J. & Liu, N. 2018. Epigenetic drift of H3K27me3 in aging links glycolysis to healthy longevity in Drosophila. Elife 7.

Maures, T. J., Greer, E. L., Hauswirth, A. G. & Brunet, A. 2011. The H3K27 demethylase UTX-1 regulates C. elegans lifespan in a germline-independent, insulin-dependent manner. Aging cell 10: 980–990.

Moreno-Hagelsieb, G. & Latimer, K. 2008. Choosing BLAST options for better detection of orthologs as reciprocal best hits. Bioinformatics 24: 319–324.

Ni, Z., Ebata, A., Alipanahiramandi, E. & Lee, S. S. 2012. Two SET domain containing genes link epigenetic changes and aging in Caenorhabditis elegans. Aging Cell 11: 315–25.

Orr, S. E. & Goodisman, M. A. 2023. Social insect transcriptomics and the molecular basis of caste diversity. Current Opinion in Insect Science 57: 101040.

Peeters, C. & Crewe, R. 1984. Insemination controls the reproductive division of labour in a ponerine ant. Naturwissenschaften 71: 50–51.

Peeters, C. & Hölldobler, B. 1995. Reproductive cooperation between queens and their mated workers: the complex life history of an ant with a valuable nest. Proceedings of the National Academy of Sciences 92: 10977–10979.

Picca, A. & Ferrucci, L. 2026. Mitochondrial quality control in human ageing and longevity. Nat Metab 8: 1464–1482.

Reeve, H. K. 1991. Polistes. Cornell University Press.

Rera, M., Clark, R. I. & Walker, D. W. 2012. Intestinal barrier dysfunction links metabolic and inflammatory markers of aging to death in Drosophila. Proceedings of the National Academy of Sciences 109: 21528–21533.

Rueppell, O. 2009. Aging of Social Insects, Organization of Insect Societies. Harvard University Press.

Sakuma, S., Zhu, E. Y., Raices, M., Zhang, P., Murad, R. & D’Angelo, M. A. 2022. Loss of Nup210 results in muscle repair delays and age-associated alterations in muscle integrity. Life Science Alliance 5: e202101216.

Schrader, S. H. 1924. Reproduction in Acroschismus wheeleri Pierce. Journal of Morphology 39: 157–205.

Sherman, B. T., Hao, M., Qiu, J., Jiao, X., Baseler, M. W., Lane, H. C., Imamichi, T. & Chang, W. 2022. DAVID: a web server for functional enrichment analysis and functional annotation of gene lists (2021 update). Nucleic Acids Research 50: W216–W221.

Somasundaram, I., Jain, S. M., Blot-Chabaud, M., Pathak, S., Banerjee, A., Rawat, S., Sharma, N. R. & Duttaroy, A. K. 2024. Mitochondrial dysfunction and its association with age-related disorders. Front Physiol 15: 1384966.

Stauch, K. L., Purnell, P. R. & Fox, H. S. 2014. Aging synaptic mitochondria exhibit dynamic proteomic changes while maintaining bioenergetic function. Aging (Albany NY) 6: 320–34.

Tricoire, H. & Rera, M. 2015. A new, discontinuous 2 phases of aging model: lessons from Drosophila melanogaster. PloS one 10: e0141920.

Uy, F. M. K., Jernigan, C. M., Zaba, N. C., Mehrotra, E., Miller, S. E. & Sheehan, M. J. 2021. Dynamic neurogenomic responses to social interactions and dominance outcomes in female paper wasps. PLoS Genetics 17: e1009474.

Vacca, N. A., Padilla-Choy, V., Ferro, J. M. & Uy, F. M. K. 2026. Transcriptomic analyses reveal how parasites exploit plasticity in caste and brain development of social wasps. BMC Biology.

Vaiserman, A. 2014. Developmental epigenetic programming of caste-specific differences in social insects: an impact on longevity. Current aging science 7: 176–186.

Vaiserman, A. M., Lushchak, V. & Koliada, A. K. (2018) Epigenetics of longevity in social insects. In: Epigenetics of Aging and Longevity. pp. 271-289. Elsevier.

Williams, G. C. 2001. Pleiotropy, Natural Selection, and the Evolution of Senescence: Evolution 11, 398-411 (1957). Science of Aging Knowledge Environment 2001: cp13-cp13.

Wilson, E. O. 1979. The evolution of caste systems in social insects. Proceedings of the American Philosophical Society 123: 204–210.

Yang, N., Occean, J. R., Melters, D. P., Shi, C., Wang, L., Stransky, S., Doyle, M. E., Cui, C. Y., Delannoy, M., Fan, J., Slama, E., Egan, J. M., De, S., Cunningham, S. C., de Cabo, R., Sidoli, S., Dalal, Y. & Sen, P. 2023. A hyper-quiescent chromatin state formed during aging is reversed by regeneration. Mol Cell 83: 1659–1676.e11.

Zane, F., Bouzid, H., Sosa Marmol, S., Brazane, M., Besse, S., Molina, J. L., Cansell, C., Aprahamian, F., Durand, S. & Ayache, J. 2023. Smurfness-based two-phase model of ageing helps deconvolve the ageing transcriptional signature. Aging Cell 22: e13946.

Zhou, Y., Ahsan, F. M., Emans, S. W. & Soukas, A. A. 2025. The nuclear pore complex connects energy sensing to transcriptional plasticity in longevity. Molecular Cell 85: 3605–3622. e10.

